# Contextual Guidance and Suppression in Visual Search: Probing Learned Attentional Settings With a Color Singleton

**DOI:** 10.64898/2026.11.25.769261

**Authors:** Siyi Chen, Nan Jin, Warina Gabriela Shlemon, Hermann J. Müller, Zhuanghua Shi

**Affiliations:** Neuro-Cognitive Psychology, Department of Psychology, LMU Munich, Germany

**Keywords:** contextual cueing, visual search, attentional capture, distractor suppression, attentional settings, eye movements

## Abstract

How does learning a spatial context shape the selection of a newly salient distractor? In two eye-tracking experiments (26 participants each), observers searched for a T among Ls in repeated (Old) or novel (New) configurations. A designated distractor occupied a fixed or variable location and became a red color singleton in the second session. Repeated configurations predicted a stable target location in Experiment 1 but not in Experiment 2. Familiar configurations yielded faster responses alongside an increased probability of initial saccades toward fixed-location singletons. These co-occurring effects were observed at outer singleton locations in Experiment 1 and at both inner and outer locations in Experiment 2. Contextual cueing was stronger in Experiment 1, where familiar configurations also increased initial target selection, reduced ordinary-distractor selection, and facilitated target acquisition. These findings suggest that learned context shapes both the priority assigned to individual search items and search efficiency following distractor selection. The singleton probe reveals how learned spatial contexts shape both the distribution of attentional priority across individual search items and the efficiency of search following distractor selection.

## Introduction

Attentional selection in visual search requires not only prioritizing task-relevant information but also limiting interference from salient, task-irrelevant stimuli. The extent to which a salient stimulus captures attention depends on the observer’s attentional control setting. Folk et al. (1992), for example, demonstrated that involuntary orienting depends on whether an irrelevant stimulus matches the properties used to select the target. However, attentional settings are not determined solely by current goals. Previous selection experience can also influence which information receives attentional priority (Awh et al., 2012; Theeuwes, 2025). An important question, therefore, is how experience with a particular search environment shapes the control of attention when new sources of distraction emerge.

Evidence for experience-dependent attentional settings comes from studies manipulating how observers search for a target. Leber and Egeth (2006) trained observers to use either a specific-feature or a singleton-detection strategy and found that their subsequent susceptibility to distraction depended on prior training, even under identical test conditions. Cosman and Vecera (2013) further associated different background scenes with these search modes. Reinstating the scenes modulated capture by an irrelevant color singleton, suggesting that contextual information can retrieve a learned attentional setting (but see Cochrane & Pratt, 2021). In these studies, the background scenes were incidental to target selection, and the learned strategy concerned the target-defining feature. Here, we ask whether experience using spatial configurations themselves to guide search or reject background information shapes the processing of a newly salient distractor.

Contextual cueing provides a useful framework for addressing this question. In the standard paradigm, observers become faster at finding a target in repeated than in novel spatial configurations (Chun & Jiang, 1998). This advantage is commonly attributed to the retrieval of learned context–target associations that guide attention toward the expected target location, although contributions from later decision and response processes have also been debated (Sisk et al., 2019). However, repetition of the distractor configuration can also facilitate search when the target location varies across encounters (Vadillo et al., 2021). Behavioral and electrophysiological findings further support a distinction between contextual guidance and context suppression as contributors to contextual facilitation (Chen et al., 2024; Chen, Merkuš, et al., 2025). In particular, Chen, Allenmark, et al. (2025) showed that uncertainty in the context–target relationship changes the pattern of facilitation, consistent with a greater role for background rejection when contextual predictions are imperfect. Thus, a repeated configuration can support efficient search not only by indicating where a target is likely to appear but also by providing information about locations or items that are unlikely to contain the target.

These two uses of contextual information may foster different attentional settings. When a repeated configuration consistently predicts a target location, observers may preferentially learn to use the configuration to guide attention toward that location. When the target varies within a repeated distractor layout, observers may instead rely more heavily on learned background information to restrict the search space. We refer to these candidate processing biases as contextual guidance and background rejection, respectively. They need not be mutually exclusive, and variable target locations do not preclude guidance based on other spatial regularities. Nevertheless, the distinction raises a testable question: does experience with these different context–target relationships influence the priority assigned to a salient distractor embedded in the learned configuration?

Previous research has examined the influence of contextual learning on attentional capture, primarily from two perspectives. First, studies combining contextual cueing with abrupt-onset distractors have shown that learned contextual guidance can counteract stimulus-driven attentional capture (Peterson & Kramer, 2001a, 2001b). Second, studies of distractor statistical learning have demonstrated that observers can learn to down-weight locations frequently occupied by salient distractors (Gaspelin et al., 2017, 2025; Sauter et al., 2018; Wang et al., 2019). Furthermore, Gao et al. (2023) demonstrated that learned spatial suppression can be configuration-dependent: when two search configurations were associated with different high-probability distractor locations, suppression was selectively expressed at the location associated with the current configuration. More recently, Jungerius, van Moorselaar, and Slagter (2024) showed that reducing contextual uncertainty facilitates the attenuation of attentional capture. However, this reduction can generalize to novel configurations, suggesting that learning may concern general task regularities rather than specific contextual associations (Jungerius, Perizonius, & Slagter, 2024). Although these findings establish that contextual experience can influence distractor processing, they leave open whether the functional role of learned context in target selection determines how salient distractors are subsequently processed. In particular, learning to use a context to predict a target location may have different consequences for attentional selection than learning to use a context to reject irrelevant background information. The present study addresses this distinction by examining attentional capture by a color singleton introduced after observers have acquired experience with different context–target relationships, without prior exposure to the salient distractor.

To address this question, we introduced a color singleton only after an initial session of search without a color singleton. We manipulated whether the designated distractor occupied a consistent or variable location. Spatial consistency might facilitate learned suppression, reducing the priority of a predictable distractor location. Alternatively, a consistently located item might acquire value as a cue to a familiar configuration, preserving or enhancing its priority despite its irrelevance to target discrimination. The singleton thus provides a probe of contextual priority that goes beyond the overall search benefit.

Two eye-tracking experiments tested these possibilities using a T-among-L search task. Participants searched repeated (Old) and newly generated (New) configurations. A designated L occupied a consistent (Fixed) or variable (Random) location: each Old–Fixed configuration had one designated site, whereas Old–Random configurations varied that site among eligible positions. New–Fixed displays also retained recurring designated-location anchors, despite changes in the surrounding configuration. The designated L became red in Session 2. Repeated configurations predicted a stable target location in Experiment 1, whereas target locations varied within repeated configurations in Experiment 2. These regimes were intended to favor contextual guidance and background rejection, respectively, without assuming that either mechanism operates exclusively.

We predicted that, if contextual guidance preserves the priority of stable contextual cues, Experiment 1 would show increased capture on Old relative to New displays for Fixed singletons, with a more positive contextual effect for Fixed than Random singletons. Alternatively, a holistic-template account would allow similar capture of Fixed and Random singletons within familiar configurations, although a nonsignificant difference would not establish holistic processing. In Experiment 2, preferential background rejection would predict reduced capture of Random singletons on Old displays; if Fixed singletons acquire contextual cue value, this reduction should be smaller for Fixed locations. A relative Fixed-priority advantage without reduced Random capture would not establish active background suppression. Reduced Fixed capture would instead be consistent with predictable-location suppression.

We assessed contextual cueing using RT and accuracy and initial overt selection using first-saccade destination. Target acquisition, preceding distractor fixations, singleton dwell, and subsequent target fixation provided complementary measures of the dynamics of search. The critical test of contextual priority was the Old–New difference in singleton capture and its modulation by location consistency. The additional eye-movement measures allowed us to explore whether familiar configurations also facilitate search following distractor selection.

## Experiment 1

### Methods

#### Participants

Twenty-six participants took part in Experiment 1 (14 women; age: M = 22.73 years, SD = 4.50, range = 18–38 years). All were right-handed and had normal or corrected-to-normal visual acuity. Sample-size planning was based on previously observed contextual facilitation with repeated distractor configurations and variable target locations (mean dz = 0.61; Vadillo et al., 2021; Chen et al., 2024), rather than on the higher-order capture interactions. Both experiments were approved by the Ethics Committee of the Faculty of Psychology and Pedagogics at Ludwig-Maximilians-Universität München. All participants provided written informed consent.

#### Apparatus and stimuli

The experiment was conducted in a dark cabin (ambient lighting: 0.35 cd/m²). Participants viewed a 21-inch CRT color monitor (1024 × 768 pixels, 85 Hz) from 60 cm, with a chin rest and forehead support stabilizing viewing distance. Eye movements were recorded with an EyeLink 1000 infrared video-based eye tracker (SR Research, Ontario, Canada; spatial resolution: 0.01°; sampling rate: 1 kHz). Saccades were identified using the tracker’s default velocity (35°/s) and acceleration (9,500°/s²) thresholds. Customized PsychoPy code controlled stimulus presentation and response recording.

Search displays (**Figure 1**) contained one T-shaped target and 16 L-shaped distractors, each subtending 1.0° of visual angle. The achromatic items (25.38 cd/m²; referred to as white throughout) appeared against a dark gray background (1.76 cd/m²). Distractors were randomly rotated by 0°, 90°, 180°, or 270°; the target pointed left or right (90° or 270°). The 64 possible locations lay on four invisible concentric rings (radii: 2°, 4°, 6°, and 8°). Distractor locations were sampled with quadrant-balancing constraints to limit salient clustering. In Experiment 1, targets were restricted to the second and third rings to limit eccentricity-related differences in response speed.

**Figure 1.**
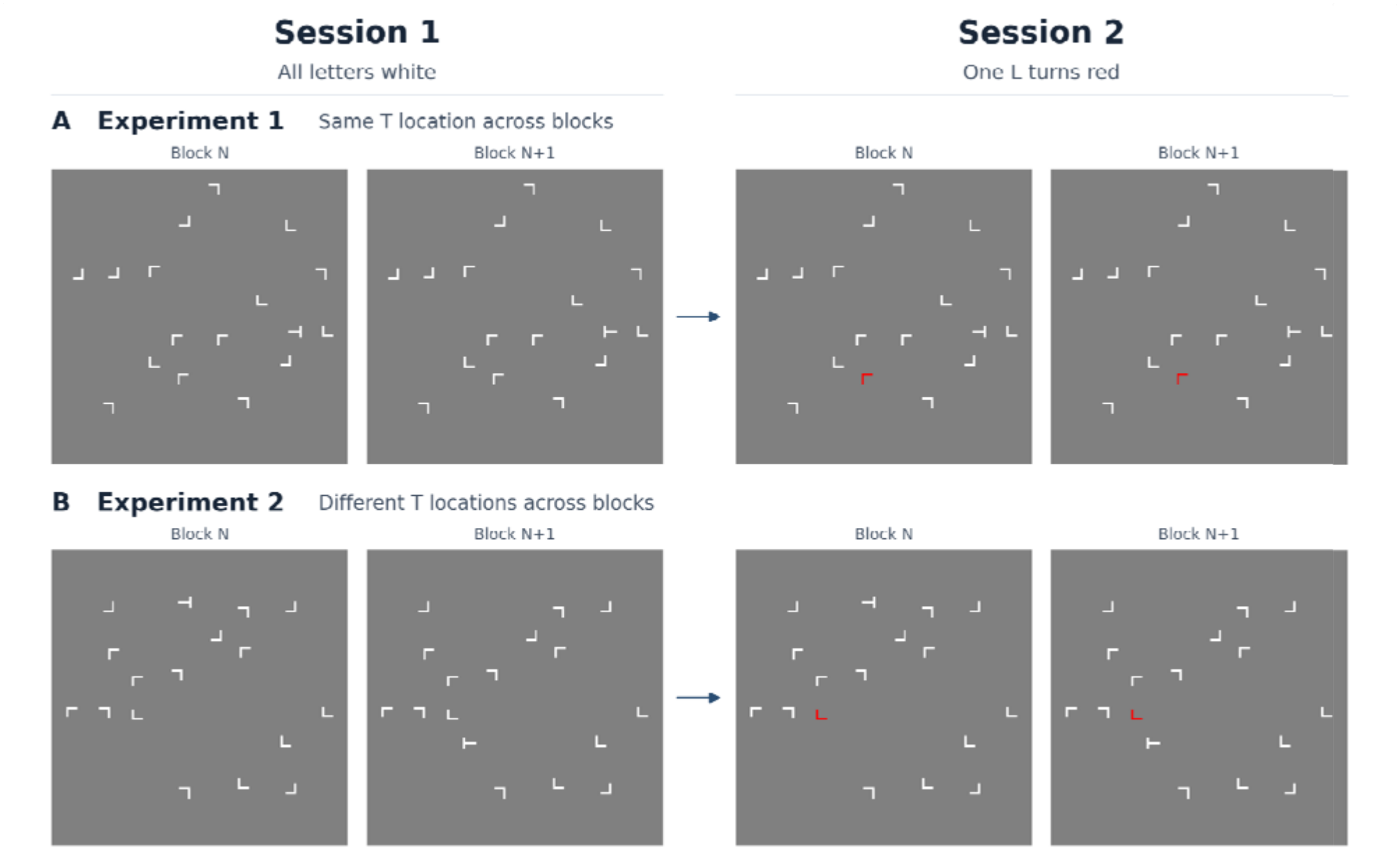
Illustrative Old–Fixed search displays in Experiments 1 and 2. Each array contained one T target and 16 L distractors. Across illustrative blocks N and N+1, the L configuration remained constant, while the target location remained fixed in Experiment 1 (A) and varied in Experiment 2 (B). All letters were white in Session 1 (left); the corresponding displays in Session 2 (right) illustrate the introduction of a red singleton at the designated L location, with all other items unchanged within each matched pair. The block labels are schematic. The scale bar represents 2° of visual angle.

#### Procedure and Design

Eye tracking was calibrated using a 13-point procedure (a 3 × 3 grid and four additional points spanning the screen), with a tolerance of 0.5° of visual angle. Participants located the T among the Ls and reported its leftward or rightward orientation as quickly and accurately as possible, using the corresponding arrow key with the left or right index finger.

A trial began with a fixation cross (0.4° × 0.4° of visual angle) in the center of the screen. Participants had to fixate on it for one second (i.e., the eye had to stay within a 2°-wide region around the cross) to trigger the search display. If participants failed to fixate properly (deviation > 2°) for five seconds, the eye tracking was calibrated anew. Once participants established central fixation, the search array appeared and remained visible for up to 1.5 s. A response made while the array was visible removed it. Participants could still respond after the array disappeared, up to 2 s after its onset. Trials with no response by that deadline were recorded as omissions. A variable blank interval then preceded the next fixation.

The within-participant design crossed Session (1, 2), Display (Old, New), and Singleton Predictability (Fixed, Random). Old displays repeated a spatial configuration, whereas New displays were regenerated. Singleton Predictability refers to the location of the designated L, which was not physically salient in Session 1.

Experiment 1 used four fixed target anchors within each Display × Singleton Predictability condition (**Figure 1A**). For Old–Fixed displays, both the occupied spatial configuration and designated distractor location repeated. Old–Random displays repeated the occupied configuration while varying which eligible nontarget location served as the designated distractor. For New–Fixed displays, the surrounding configuration was regenerated while the designated distractor location remained tied to one of four anchor profiles. New–Random displays combined newly generated configurations with variable designated distractor locations. Thus, stable target anchors were present in all four conditions, including the New conditions.

Each session scheduled 24 blocks, with four trials per Display × Singleton Predictability condition in a full 16-trial block. Four Old configurations per predictability condition recurred across blocks, with their sequence shuffled independently across sessions. The designated L was white in Session 1 and red in Session 2.

Participants practiced with randomly generated displays before the main task. Experiment 1 used eight practice trials (four displays presented twice); the standard Experiment 2 schedule used 32 (16 displays presented twice), although some archived runs contained one pass. Both experiments comprised 766 main search trials: 383 per session, with 23 blocks of 16 trials and a final block of 15. Eye tracking was calibrated at the start of each session. Participants could take a break after every 96 trials and received accuracy feedback.

After the second search session, participants completed a two-pass recognition procedure. They first viewed 32 displays. In the standard procedure, the same displays were then presented in a new random order for the recognition judgments used in the analysis. The set contained eight displays from each of the Old–Fixed, Old–Random, and New–Fixed conditions, plus eight newly generated New–Random displays. Participants judged whether the spatial configuration had recurred during the main search task. They pressed F for “old” and J for “new”; earlier versions of Experiment 2 recorded the corresponding responses with the left and right arrow keys.

### Data analyses

#### Behavioral and eye-movement measures

Response time (RT) was measured from display onset to response. RT analyses retained correct trials with finite RTs >200 ms and no greater than the participant × session × display × predictability mean plus 2.5 sample SDs. The mean and SD were calculated from unique, correct, nonmissing trials before applying the lower bound. Incorrect trials remained eligible for accuracy and eye-movement analyses when the relevant measurements were valid. Accuracy was coded as correct (1) or incorrect (0).

Eye events were aligned to trial-specific search intervals using event identifiers and timestamps, accounting for recording-clock resets. The first usable saccade endpoint was selected in event order. Usable saccades had valid tracker status, positive duration, and finite endpoint coordinates (|x|, |y| <100°). Circular areas of interest (AOIs) comprised locations <3.5° from the target or designated distractor center. Overlapping AOIs were resolved by proximity, with exact ties assigned to the target. Distractor-directed first-saccade probability was coded as 1 for endpoints assigned to the designated L and 0 for other usable endpoints; missing endpoints were excluded. Target-first latency was the interval from display onset to the first saccade endpoint, conditional on target assignment (retained range: >80 and <3,000 ms). The designated L was not a color singleton in Session 1.

#### Mixed-effects models

Trial-level RT and conditional target-first latency were analyzed with Gaussian linear mixed models fitted by maximum likelihood (REML = FALSE). Accuracy and selection probabilities were analyzed with binomial-logit generalized linear mixed models using the Laplace approximation. All mixed models included a participant random intercept. Within each experiment, three factorial models were fitted, including all interactions among the listed predictors:

#### Session-averaged model

Outcome ∼ Session × Display × Singleton Predictability. This model estimated contextual cueing and its modulation by singleton-location consistency within each session.

#### Spatial model (Session 2)

Outcome ∼ Display × Singleton Predictability × Ring. Ring distinguished Inner (rings 1–2) and Outer (rings 3–4) designated-distractor locations. Outcomes were RT, distractor-directed first-saccade probability, and conditional target-first latency.

#### Continuous-block model

Outcome ∼ Session × Display × Singleton Predictability × Block. Blocks were numbered 1–48 (24 per session) and centered at 24.5 without standardization. Session interactions allowed separate slopes and a discontinuity at singleton introduction. Block × Display tested changes in contextual cueing on the model’s linear-predictor scale; Block × Display × Singleton Predictability tested whether these changes differed between Fixed and Random. Their interactions with Session tested differences in slopes between sessions. Session-specific trends were evaluated within the observed block ranges.

Categorical predictors used sum-to-zero coding (+1/−1 for Session 1/2, Display New/Old, Singleton Predictability Fixed/Random, and Ring Inner/Outer). Non-block terms in the continuous-block model were evaluated at block 24.5, a model reference rather than an observed trial. Session differences cannot isolate learning from singleton introduction or other changes over time. Outcome-specific eligibility criteria were consistent across models.

#### Between-experiment comparisons

Combined models for RT and designated-distractor selection included Experiment × Session × Display × Singleton Predictability, with random intercepts for participants nested within Experiment. Session-2 contrasts compared contextual cueing between experiments for Fixed and Random separately, their equal-weight mean, and Fixed-minus-Random modulation. Overall red-L capture was compared across all four Display × Predictability cells. Holm correction was retained for the families of between-experiment follow-up contrasts. Between-experiment inference assumes independent enrollment, which could not be verified.

#### Initial target and ordinary-distractor selection

For usable first saccades in both sessions, endpoints were assigned to the nearest of all 17 item centers when the distance was <3.5°, rather than using the two-AOI rule. Selection of the target and of any of the 15 ordinary white Ls were coded as separate binary outcomes; off-item endpoints were nonselections for both. Within each experiment, contextual effects and session differences in these binary outcomes were evaluated with Session, Display, Singleton Predictability, and their interactions. The separate Session-2 between-experiment analysis used a binomial-logit mixed model with Experiment × Display × Singleton Predictability and a participant random intercept.

#### Target acquisition and singleton fixation

Native fixations were retained if they had status zero, duration >10 ms, finite mean gaze coordinates (|x|, |y| <100°), and began and ended within the message-bounded search interval. Target and designated-L fixations used the two-AOI rule in both sessions. Target acquisition was measured from display onset to the first valid target-fixation onset; first recorded target-directed saccade landing at any rank was analyzed separately. On trials with an observed target fixation, we counted preceding fixations ending by its onset, including a separate count of fixations nearest a displayed L within 3.5° (excluding off-item fixations). Designated-distractor dwell was the duration of its first recorded fixation, irrespective of rank (white L in Session 1, red L in Session 2). We also measured the probability of a subsequent target fixation and, when both fixations occurred, the interval between their onsets.

Session-related effects on fixation and landing measures were assessed in relation to Display and Singleton Predictability. For the separate participant-level follow-up analyses, two-sided paired t tests on participant cell means assessed Fixed and Random contextual effects, their equal-weight mean, and their difference within each experiment; Welch *t* tests assessed corresponding between-experiment differences. Contrasts required at least five observations per contributing cell and at least 10 participants per group.

#### Recognition sensitivity

We scored a response of “old” to an Old probe as a hit and to a New probe as a false alarm. For each participant and analysis (pooled or condition-specific), hit and false-alarm rates from the second-pass decisions were corrected as (hits + 0.5)/(answered Old probes + 1) and (false alarms + 0.5)/(answered New probes + 1). Recognition sensitivity (*d*′) was the difference between their standard-normal transforms. We first pooled across predictability (16 Old and 16 New probes) and tested *d*′ against zero using a two-sided one-sample *t* test in each experiment. We then computed *d*′ separately for Fixed and Random (eight Old and eight New probes each) and compared them using a two-sided paired *t* test, reporting p values for each experiment. Omissions were excluded from the denominators. One Experiment 1 participant provided no recognition responses and was excluded.

#### Statistical inference and reporting

Omnibus mixed-model terms were tested using Type-III Satterthwaite F tests (Gaussian) or Wald χ² tests (binomial). Model-term contrasts (Δ) rescaled sum-coded coefficients without changing their tests, averaging equally over other categorical factors at the specified reference. RT and conditional target-first latency cueing were expressed as New−Old (ms). The additional target-acquisition and dwell contrasts and Figure 10 use Old−New for timing, so negative values indicate faster performance on Old displays. Probability and fixation-count contrasts use Old−New; positive capture differences indicate greater selection on Old displays. Session-change contrasts in the additional eye-movement analyses use Session 2−Session 1. Predictability modulation was Fixed minus Random cueing; other factor contrasts were Session 1−Session 2 and Inner−Outer. Block slopes were expressed per block. Binary model terms were reported in log-odds units; probability contrasts were expressed in percentage points using fixed-effect predictions. Estimated marginal means and direct contrasts used the fitted coefficient covariance.

All 95% confidence intervals were nominal, with Satterthwaite or normal-Wald uncertainty for Gaussian or binomial model terms, respectively. Individual two-condition contrasts and omnibus tests are reported with p values. Holm correction was retained for families of between-experiment follow-up tests.

## Results

### Session-averaged response time and accuracy

A session-averaged model including Session, Display, Singleton Predictability, and their interactions, with a participant random intercept showed that repeated configurations facilitated search (Figure 2). Responses were faster for Old than New displays, Δ = 65.25 ms, 95% CI [58.33, 72.17], *F*(1, 18508.09) = 341.34, *p* < .001. Response time also decreased from Session 1 to Session 2, Δ = 65.08 ms, 95% CI [58.15, 72.00], *F*(1, 18508.06) = 339.54, *p* < .001. The Display × Singleton Predictability interaction was reliable, Δ = 51.78 ms, 95% CI [37.94, 65.63], *F*(1, 18508.08) = 53.75, *p* < .001, whereas the Session × Display × Singleton Predictability interaction was not, Δ = 10.66 ms, 95% CI [−17.03, 38.35], *F*(1, 18508.03) = 0.57, *p* = .450. All four Session × Singleton Predictability RT cueing contrasts were positive. In Session 1, Fixed-condition cueing was 79.46 ms, 95% CI [65.58, 93.34], *z* = 11.22, *p* < .001. Random-condition cueing was 22.35 ms, 95% CI [8.43, 36.27], *z* = 3.15, *p* = .002. In Session 2, the Fixed benefit was 102.82 ms, 95% CI [89.03, 116.62], *z* = 14.61, *p* < .001. The Random benefit was 56.37 ms, 95% CI [42.59, 70.15], *z* = 8.02, *p* < .001. The direct Fixed−Random cueing contrast in Session 2 was 46.45 ms, 95% CI [26.96, 65.95], *z* = 4.67, *p < .001*.

**Figure 2.**
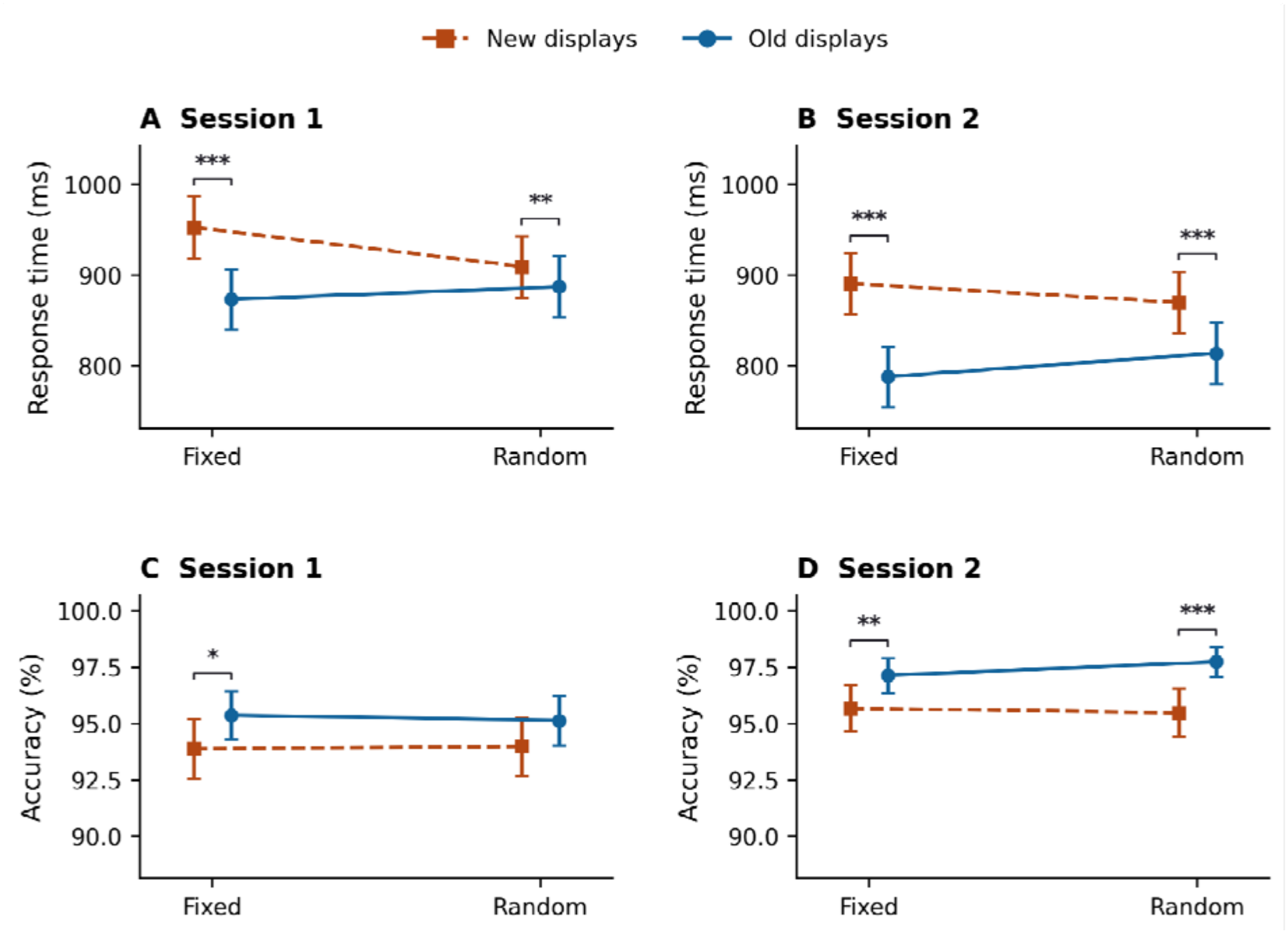
Response time and accuracy in Experiment 1. Model-estimated mean RT (A, B) and percentage correct (C, D) for Session 1 (A, C) and Session 2 (B, D), separately for Fixed and Random designated-distractor locations. Blue circles and solid lines denote Old displays; orange squares and dashed lines denote New displays. Error bars show nominal 95% confidence intervals. Brackets compare Old and New within each condition (one, two, and three asterisks denote p < .05, p < .01, and p < .001, respectively).

Old displays also produced higher accuracy, Δ = 0.415 log-odds units, 95% CI [0.278, 0.552], χ²(1) = 35.19, *p* < .001. In Session 2, the Old−New accuracy difference for Fixed trials was 1.46 percentage points, 95% CI [0.43, 2.48], *z* = 2.79, *p* = .005. The Random-condition difference was 2.25 percentage points, 95% CI [1.22, 3.28], *z* = 4.29, *p* < .001. Thus, the observed RT advantage was accompanied by better accuracy. Accuracy did not show a reliable Display × Singleton Predictability interaction, Δ = −0.110 log-odds units, 95% CI [−0.384, 0.165], χ²(1) = 0.61, *p* = .434.

### Target acquisition

Target acquisition became more efficient from Session 1 to Session 2 (Figure 3A–C): first target landing and first target fixation occurred 46.07 ms and 38.78 ms earlier, respectively (both p < .001), and the number of preceding L fixations decreased by 0.148 (p = .003). Session-related interactions were not reliable (ps = .834–.980). In Session 1, contextual effects on landing latency, fixation latency, and preceding L count were not reliable (ps ≥ .052). In Session 2, averaging across singleton predictability, Old displays yielded earlier target landing (Old−New Δ = −47.93 ms, p < .001), earlier target fixation (Δ = −37.18 ms, p = .008), and fewer preceding L fixations (Δ = −0.138, p = .045). The contextual effects on the two timing measures were descriptively larger in Fixed than Random trials, but none of the Fixed-minus-Random contextual contrasts was reliable (ps ≥ .447).

**Figure 3.**
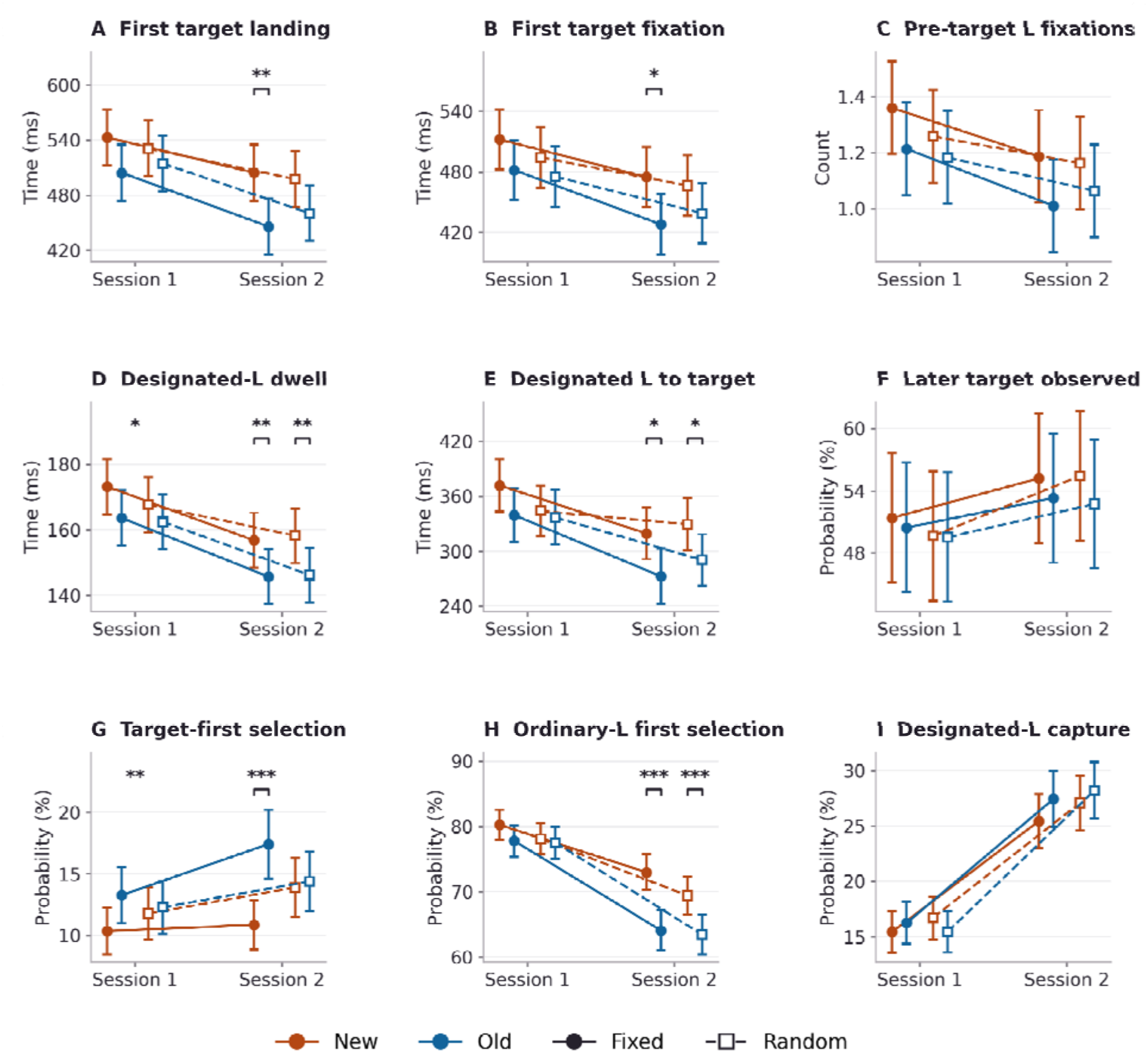
Eye-movement outcomes in Experiment 1. Panels A–C show latency to the first target-directed saccade landing at any rank, latency to the first target fixation, and the number of L fixations preceding the first target fixation. Panels D–F show the duration of the first fixation on the designated L, the onset-to-onset interval from that fixation to a later target fixation when observed, and the probability of observing a later target fixation, respectively. Panels G–I show first-saccade selection probabilities for the target, any ordinary L, and the designated-L AOI, respectively. The designated L was white in Session 1 and red in Session 2; it was excluded from the ordinary-L category in both sessions. Points show model-estimated means with nominal 95% confidence intervals. Blue denotes Old and orange New; filled circles and solid lines denote Fixed, and open squares and dashed lines denote Random. Session 1 asterisks indicate Old–New contrasts averaged equally over Fixed and Random; Session 2 brackets indicate Old–New contrasts within each predictability condition. One, two, and three asterisks indicate p < .05, p < .01, and p < .001, respectively.

### Singleton fixation and subsequent target acquisition

Relative to Session 1, first designated-L dwell and the interval from that fixation to a later target fixation decreased in Session 2 (Δ = −15.00 ms and −45.07 ms, respectively; both p < .001; Figure 3D–F). Subsequent target-fixation probability also increased (Δ = 3.92 pp, p = .026), and the Session × Display × Predictability interactions were not reliable (ps ≥ .514). In Session 1, first dwell on the designated white L was shorter on Old displays (Δ = −7.40 ms, p = .011), whereas the subsequent target interval and probability did not differ reliably (ps ≥ .143). In Session 2, Old displays shortened singleton dwell (Δ = −11.56 ms, p < .001) and the interval to a later target fixation (Δ = −43.05 ms, p = .002), averaged across predictability. The probability of observing a subsequent target fixation did not differ reliably (Δ = −2.30 pp, p = .355). None of these contextual effects differed reliably between Fixed and Random (ps ≥ .775).

### Initial target and ordinary-distractor selection

From Session 1 to Session 2, target-first selection increased (Δ = 2.22 pp) and ordinary-L-first selection decreased (Δ = −10.95 pp; both p < .001; Figure 3G–H). The Session × Display interaction for ordinary-L selection was reliable (χ²(1) = 14.72, p < .001), whereas neither three-way interaction was reliable (ps ≥ .102). In Session 1, Old displays increased target-first selection (Δ = 1.72 pp, 95% CI [0.44, 3.00], p = .008), but did not reliably reduce ordinary-L selection (Δ = −1.52 pp, p = .068). In Session 2, the contextual increase in target-first selection was larger for Fixed (6.57 pp, p < .001) than Random trials (0.50 pp, p = .612; direct modulation Δ = 6.08 pp, p < .001). Ordinary-L selection decreased on Old displays in both Fixed (Δ = −8.94 pp) and Random trials (Δ = −5.98 pp; both p < .001), without reliable predictability modulation (p = .117).

### Distractor-directed first saccades

First-saccade selection of the designated L increased after it became red (Session 2−Session 1 Δ = 11.11 pp, 95% CI [9.84, 12.38], p < .001; Figure 3I). The Session × Display × Predictability interaction was not reliable (p = .444). In Session 1, designated white-L selection did not differ between Old and New displays (Δ = −0.22 pp, p = .764). In Session 2, contextual effects on red-L capture were not reliable in either Fixed (Δ = 2.01 pp, p = .110) or Random trials (Δ = 1.15 pp, p = .368), nor did they differ reliably (Δ = 0.86 pp, p = .630).

### Session-2 ring-conditioned effects

Distractor eccentricity strongly structured first-saccade capture by the singleton in Session 2 (**Figure 4**). The Ring term was Δ = 1.097 log-odds units, 95% CI [1.003, 1.191], χ²(1) = 520.82, *p* < .001. The Display × Predictability term in the ring-conditioned model was not significant: Δ = 0.018 log-odds units, 95% CI [−0.168, 0.203], χ²(1) = 0.04, *p* = .850. The Display × Ring interaction was significant: Δ = −0.323 log-odds units, 95% CI [−0.512, −0.133], χ²(1) = 11.15, *p* < .001. The three-way Display × Predictability × Ring term was Δ = −0.487 log-odds units, 95% CI [−0.864, −0.111], χ²(1) = 6.43, *p* = .011. For Fixed trials, the Inner Old−New capture difference was -5.62 percentage points, 95% CI [-10.28, -0.95], *z* = -2.36, *p* = .018. The Outer difference was 4.84 percentage points, 95% CI [2.09, 7.60], *z* = 3.44, *p* < .001.

**Figure 4.**
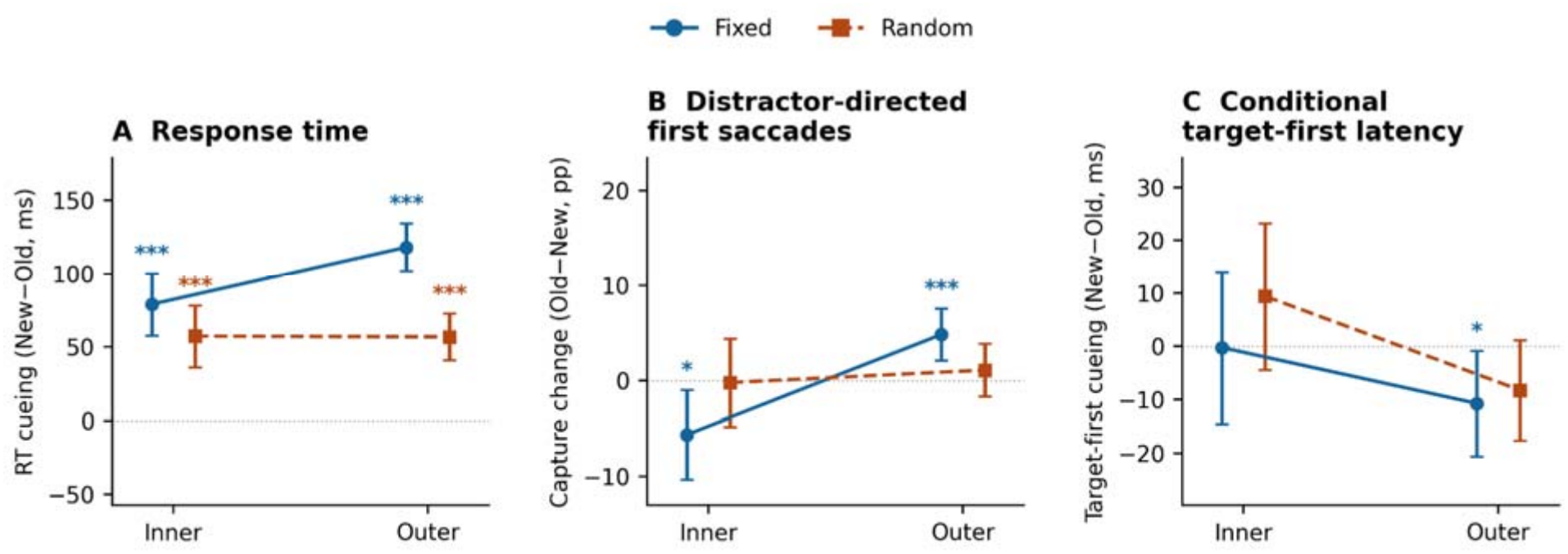
Contextual effects by designated-distractor eccentricity in Session 2 of Experiment 1. Panels A–C show RT cueing, change in red-L-directed first-saccade probability, and cueing in first-saccade endpoint latency conditional on target-first selection, respectively. Timing contrasts are New−Old (ms), so positive values indicate faster performance on Old displays; capture contrasts are Old−New (percentage points, pp), so positive values indicate increased capture on Old displays. Inner comprises rings 1–2 and Outer rings 3–4. Blue circles and solid lines denote Fixed; orange squares and dashed lines denote Random. Points are model-estimated contrasts with nominal 95% confidence intervals; the dotted line marks zero. Asterisks indicate tests of each plotted contrast against zero (p < .05, p < .01, and p < .001 for one, two, and three asterisks, respectively), not tests of interactions.

For response time, the Display × Predictability × Ring term was significant: Δ = −39.56 ms, 95% CI [−77.34, −1.77], F(1, 9325.89) = 4.21, p = .040.

### Continuous-block learning across sessions

**Figure 5** displays observed blockwise means with fitted trends overlaid. The continuous-block models separately tested overall changes in performance and changes in contextual cueing. The fitted RT trend decreased more steeply during Session 1 than Session 2. The Block term was Δ = −2.824 ms/block, 95% CI [−3.325, −2.323], F(1, 18508.07) = 121.99, p < .001, and Session × Block was Δ = −4.579 ms/block, 95% CI [−5.582, −3.577], F(1, 18508.09) = 80.21, p < .001. The Block × Display term was Δ = 1.371 ms/block, 95% CI [0.369, 2.373], F(1, 18508.06) = 7.19, p = .007. This nominal model test indicated a linear change in RT cueing, averaged over sessions and singleton predictability. Block × Display × Singleton Predictability was Δ = 0.634 ms/block, 95% CI [−1.371, 2.638], F(1, 18508.07) = 0.38, p = .535, and its interaction with Session was Δ = −1.570 ms/block, 95% CI [−5.579, 2.439], F(1, 18508.04) = 0.59, p = .443. These direct tests did not establish predictability-dependent changes in cueing slopes.

**Figure 5.**
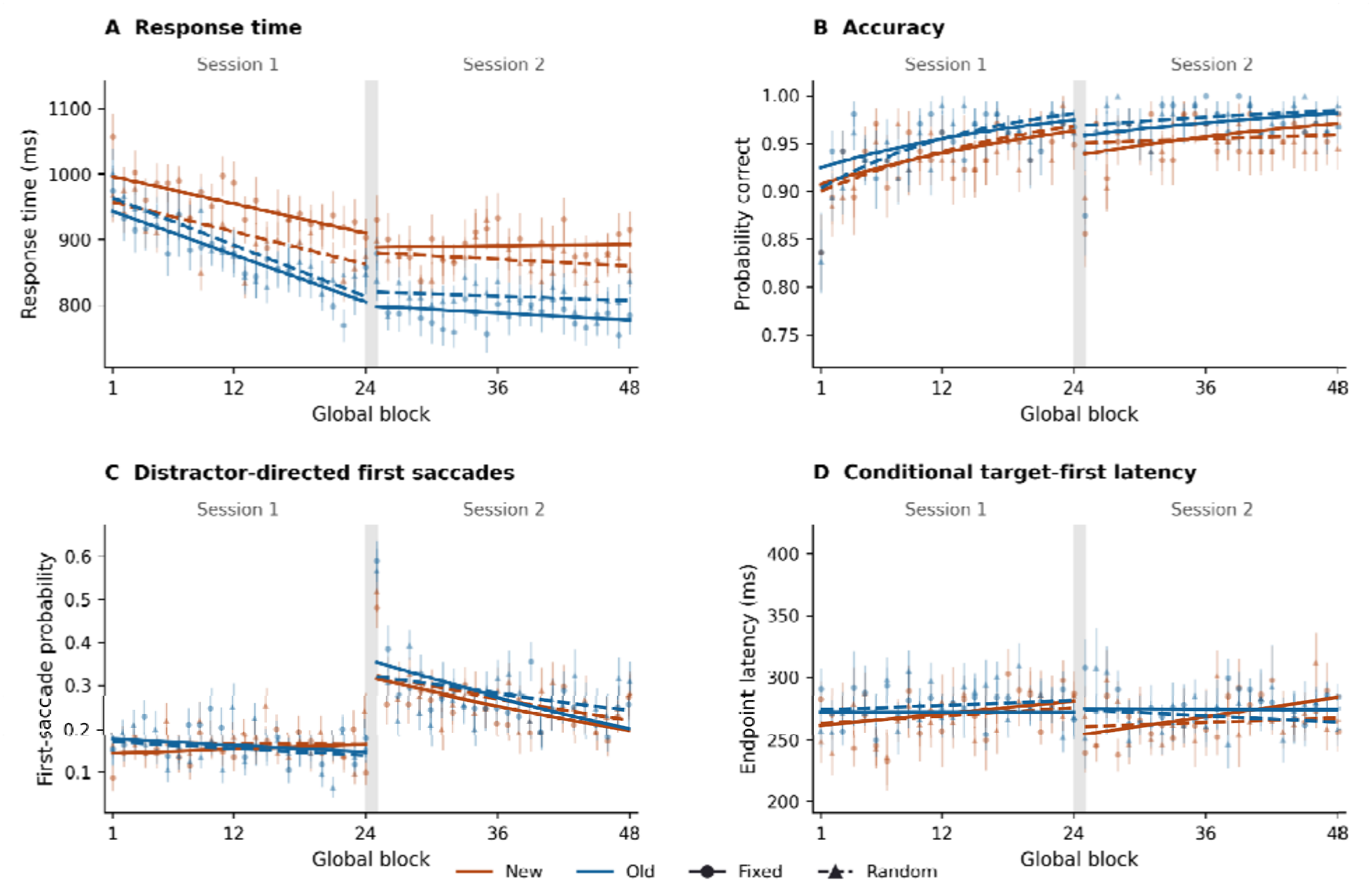
Blockwise performance and fitted learning trends in Experiment 1. Panels A–D show RT, accuracy, designated-L-directed first-saccade probability, and conditional target-first endpoint latency, respectively. Points are equally weighted means of participant-level means within each Block × Display × Predictability cell; error bars represent ±1 SEM across contributing participants. Lines show continuous-block mixed-model predictions, with separate slopes for each session; no model confidence bands are plotted. Blue denotes Old and orange New; circles and solid lines denote Fixed, and triangles and dashed lines denote Random. Blocks 1–24 comprise Session 1 (all items white); blocks 25–48 comprise Session 2 (designated L red). The gray band marks the session boundary.

In the continuous-block model, accuracy increased across blocks, with a Block term of Δ = 0.041 log-odds units/block, 95% CI [0.031, 0.051], χ²(1) = 62.39, p < .001. The target-first-latency Block term was Δ = 0.360 ms/block, 95% CI [0.074, 0.647], F(1, 5366.32) = 6.08, p = .014 and provided nominal evidence of an overall linear trend in conditional latency.

The fitted distractor-directed first-saccade probability declined across Session 2, whereas the fitted Session-1 trends were comparatively flat. The Block term was Δ = −0.014 log-odds units/block, 95% CI [−0.019, −0.009], χ²(1) = 29.99, p < .001, and Session × Block was Δ = 0.021 log-odds units/block, 95% CI [0.011, 0.031], χ²(1) = 16.52, p < .001. However, Block × Display × Predictability was Δ = −0.010 log-odds units/block, 95% CI [−0.030, 0.010], χ²(1) = 0.97, p = .325, and the four-way interaction with Session was Δ = 0.004 log-odds units/block, 95% CI [−0.036, 0.045], χ²(1) = 0.05, p = .832. The decline in capture therefore did not establish predictability-specific changes in contextual modulation.

### Recognition sensitivity

Pooled old/new discrimination did not differ significantly from chance (mean *d*′ = 0.116, 95% CI [−0.056, 0.288], *t*(24) = 1.39, *p* = .178). We then compared discrimination for Fixed and Random probes. Mean *d*′ was 0.132 for Fixed and 0.094 for Random.

The paired difference was not significant (Δ = 0.039, 95% CI [−0.332, 0.409], *t*(24) = 0.21, *p* = .832).

## Experiment 2

### Methods

Twenty-six participants contributed complete two-session datasets in Experiment 2 (12 women; age: M = 24.62 years, SD = 3.37, range = 21–36 years). The apparatus and general procedure were as in Experiment 1, with the differences described below.

Unlike Experiment 1, Experiment 2 varied target locations within each condition (Figure 1B). Across participant × session × condition cells, targets occupied 21–50 distinct locations. Thus, target-location sampling varied across participants, while repeated distractor configurations retained spatial constraints. As in Experiment 1, participants completed two 383-trial sessions, with the color singleton introduced only in Session 2.

## Results

### Session-averaged response time and accuracy

Responses were faster for Old than New configurations across sessions (**Figure 6**), Δ = 14.00 ms, 95% CI [6.58, 21.42], F(1, 17791.02) = 13.68, p < .001. Responses were also faster in Session 2, Δ = 49.68 ms, 95% CI [42.26, 57.10], F(1, 17791.12) = 172.25, p < .001. Neither the Display × Predictability interaction, Δ = 9.36 ms, 95% CI [−5.47, 24.20], F(1, 17791.02) = 1.53, p = .216, nor the Session × Display × Predictability interaction, Δ = 20.66 ms, 95% CI [−9.02, 50.33], F(1, 17791.02) = 1.86, p = .172, was reliable.

**Figure 6.**
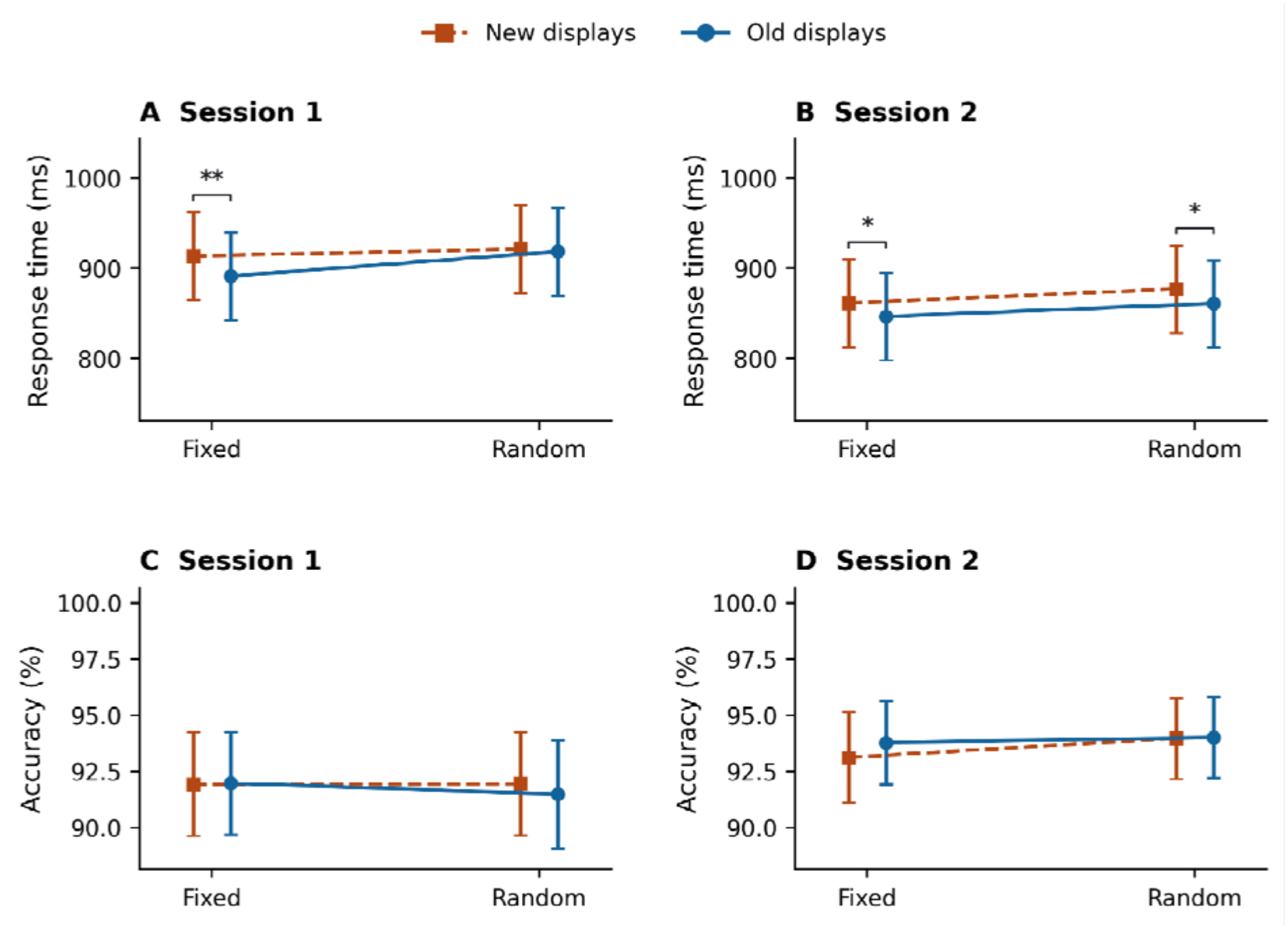
Response time and accuracy in Experiment 2. Model-estimated mean RT (A, B) and percentage correct (C, D) for Session 1 (A, C) and Session 2 (B, D), separately for Fixed and Random designated-distractor locations. Blue circles and solid lines denote Old displays; orange squares and dashed lines denote New displays. Error bars show nominal 95% confidence intervals. Brackets compare Old and New within each condition (one, two, and three asterisks denote p < .05, p < .01, and p < .001, respectively).

In Session 2, the Fixed-condition display benefit was 15.02 ms, 95% CI [0.22, 29.82], z = 1.99, p = .047. The Random-condition display benefit was 15.99 ms, 95% CI [1.26, 30.72], z = 2.13, p = .033. The Fixed-Random direct difference was minimal: -0.97 ms, 95% CI [-21.85, 19.91], z = -0.09, p = .928.

Accuracy improved across sessions, Δ = −0.284 log-odds units, 95% CI [−0.386, −0.183], χ²(1) = 30.08, p < .001, but did not differ reliably between Old and New displays, Δ = 0.014 log-odds units, 95% CI [−0.087, 0.116], χ²(1) = 0.08, p = .783. The Session-2 Fixed accuracy difference was 0.66 percentage points, 95% CI [-0.63, 1.95], z = 1.00, p = .317. The Random accuracy difference was small: 0.04 percentage points, 95% CI [-1.19, 1.26], z = 0.06, p = .955.

### Target acquisition

As in Experiment 1, target acquisition improved from Session 1 to Session 2 (**Figure 7**): first target landing and first target fixation occurred 28.22 ms and 29.64 ms earlier, respectively, and preceding L fixations decreased by 0.134 (all p < .001). The Session × Display interaction for first target fixation was nominal (p = .023), whereas none of the three-way interactions was reliable (ps ≥ .166). In Session 1, contextual effects on acquisition times and preceding L count were not reliable (ps ≥ .244). In Session 2, Old displays yielded earlier target landing (Old−New Δ = −15.35 ms, p = .029) and fixation (Δ = −16.64 ms, p = .040), averaged across predictability, but did not reliably reduce preceding L fixations (Δ = −0.061, p = .116). None of these contextual effects differed reliably between Fixed and Random (ps ≥ .583).

**Figure 7.**
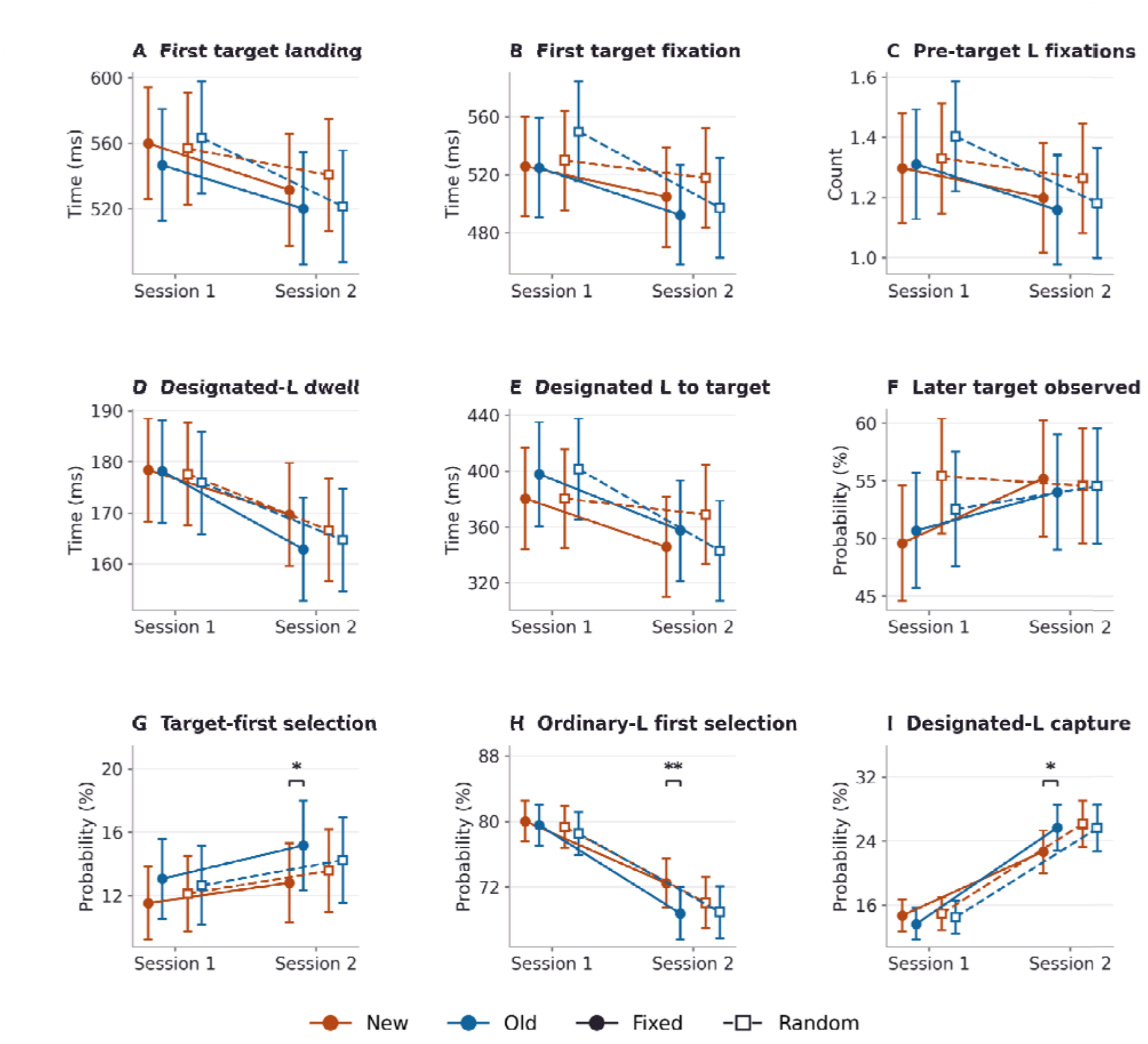
Eye-movement outcomes in Experiment 2. Panels A–C show latency to the first target-directed saccade landing at any rank, latency to the first target fixation, and the number of L fixations preceding the first target fixation. Panels D–F show the duration of the first fixation on the designated L, the onset-to-onset interval from that fixation to a later target fixation when observed, and the probability of observing a later target fixation, respectively. Panels G–I show first-saccade selection probabilities for the target, any ordinary L, and the designated-L AOI, respectively. The designated L was white in Session 1 and red in Session 2; it was excluded from the ordinary-L category in both sessions. Points show model-estimated means with nominal 95% confidence intervals. Blue denotes Old and orange New; filled circles and solid lines denote Fixed, and open squares and dashed lines denote Random. Session 1 asterisks indicate Old–New contrasts averaged equally over Fixed and Random; Session 2 brackets indicate Old–New contrasts within each predictability condition. One, two, and three asterisks indicate p < .05, p < .01, and p < .001, respectively.

### Singleton fixation and subsequent target acquisition

From Session 1 to Session 2, first designated-L dwell decreased by 11.55 ms (p < .001), and the interval to a later target fixation decreased by 36.20 ms (p < .001); subsequent target-fixation probability did not increase reliably (p = .082). The three-way interactions with Session were not reliable (ps ≥ .271). Neither session showed reliable contextual effects on dwell, subsequent target-fixation interval, or subsequent target-fixation probability (Session 1 ps ≥ .155; Session 2 averaged contrasts ps ≥ .120). Session-2 contextual effects did not reliably differ between Fixed and Random (ps ≥ .151).

### Initial target and ordinary-distractor selection

Target-first selection increased from Session 1 to Session 2 (Δ = 1.61 pp, p < .001), whereas ordinary-L-first selection decreased (Δ = −9.30 pp, p < .001). Neither three-way interaction with Session was reliable (ps ≥ .280). In Session 1, neither target-first nor ordinary-L-first selection differed reliably between Old and New displays (ps ≥ .116). In Session 2, target-first selection was higher on Old displays averaged across predictability (Δ = 1.52 pp, p = .028), principally in Fixed trials (Δ = 2.36 pp, p = .016; Random Δ = 0.68 pp, p = .486). Ordinary-L selection was lower on Old displays (Δ = −2.41 pp, p = .009), with a significant reduction in Fixed (Δ = −3.69 pp, p = .005) but not Random trials (Δ = −1.14 pp, p = .387). Neither target-first nor ordinary-L contextual modulation differed reliably between Fixed and Random (target-first p = .220; ordinary-L p = .168).

### Distractor-directed first saccades

Selection of the designated L increased after its color changed (Session 2−Session 1 Δ = 10.58 pp, 95% CI [9.24, 11.92], p < .001). The Session × Display × Predictability interaction was not reliable (p = .094). In Session 1, designated white-L selection did not differ reliably between Old and New displays (Δ = −0.74 pp, p = .290). In Session 2, Old displays increased capture in Fixed trials (Δ = 2.99 pp, 95% CI [0.59, 5.39], p = .014), whereas the Random contrast was not reliable (Δ = −0.58 pp, 95% CI [−3.03, 1.86], p = .639). The contextual modulation was larger for Fixed than Random singletons (Δ = 3.58 pp, 95% CI [0.15, 7.00], p = .041).

### Session-2 ring-conditioned effects

Distractor eccentricity strongly structured first-saccade capture (**Figure 8**). The Ring term was Δ = 1.149 log-odds units, 95% CI [1.050, 1.249], χ²(1) = 513.58, p < .001. The Display × Singleton Predictability term in the ring-conditioned model was Δ = 0.386 log-odds units, 95% CI [0.191, 0.582], χ²(1) = 14.97, p < .001. The three-way Display × Predictability × Ring term was Δ = 0.438 log-odds units, 95% CI [0.040, 0.837], χ²(1) = 4.65, p = .031. The three-way model term provided evidence that predictability modulation differed between rings on the log-odds scale. For Fixed trials, Old displays increased capture at Inner locations, 11.22 percentage points, 95% CI [5.86, 16.58], z = 4.11, p < .001. Capture also increased at Outer locations, 3.11 percentage points, 95% CI [0.58, 5.64], z = 2.41, p = .016. The Fixed−Random modulation was 14.52 percentage points, 95% CI [7.08, 21.96], z = 3.83, p < .001, in the Inner ring and 2.32 percentage points, 95% CI [-1.29, 5.92], z = 1.26, p = .208, in the Outer ring.

**Figure 8.**
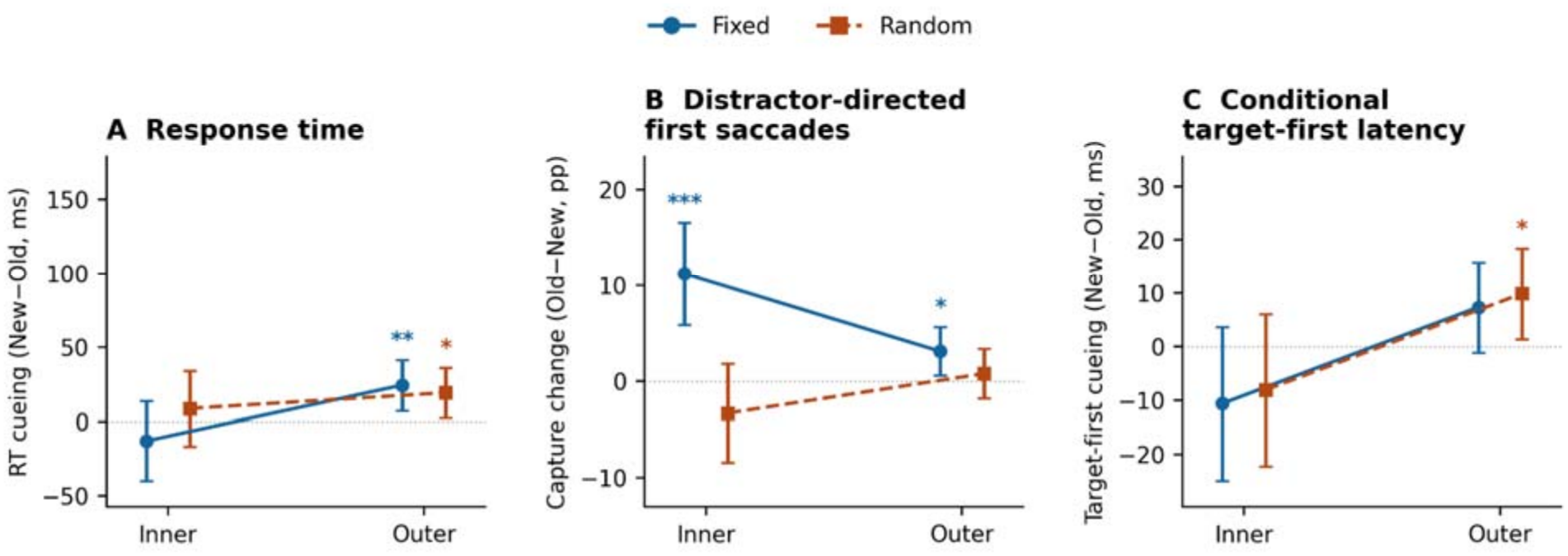
Contextual effects by designated-distractor eccentricity in Session 2 of Experiment 2. Panels A–C show RT cueing, change in red-L-directed first-saccade probability, and cueing in first-saccade endpoint latency conditional on target-first selection, respectively. Timing contrasts are New−Old (ms), so positive values indicate faster performance on Old displays; capture contrasts are Old−New (percentage points, pp), so positive values indicate increased capture on Old displays. Inner comprises rings 1–2 and Outer rings 3–4. Blue circles and solid lines denote Fixed; orange squares and dashed lines denote Random. Points are model-estimated contrasts with nominal 95% confidence intervals; the dotted line marks zero. Asterisks indicate tests of each plotted contrast against zero (p < .05, p < .01, and p < .001 for one, two, and three asterisks, respectively), not tests of interactions.

For response time, the Display × Singleton Predictability × Ring term was Δ = −26.81 ms, 95% CI [−71.22, 17.60], F(1, 8974.55) = 1.40, p = .237. For conditional target-first latency, the same term was Δ = 0.01 ms, 95% CI [−23.67, 23.68], F(1, 2831.16) = 0.00, p = 1.000. Neither outcome showed clear evidence of this interaction. Ring-conditioned effects describe the specified spatial model and need not equal the unstratified observed-mixture contrast.

### Continuous-block learning across sessions

**Figure 9** displays observed blockwise means with fitted trends overlaid. The continuous-block models separately tested overall changes in performance and changes in contextual cueing. The fitted RT trend decreased more steeply during Session 1 than Session 2. The Block term was Δ = −2.234 ms/block, 95% CI [−2.771, −1.696], F(1, 17791.12) = 66.37, p < .001, and Session × Block was Δ = −4.386 ms/block, 95% CI [−5.461, −3.311], F(1, 17791.06) = 63.96, p < .001. The Block × Display term was Δ = 0.605 ms/block, 95% CI [−0.470, 1.679], F(1, 17791.04) = 1.22, p = .270. There was no clear overall linear change in RT cueing. Block × Display × Predictability was Δ = −2.798 ms/block, 95% CI [−4.948, −0.648], F(1, 17791.03) = 6.51, p = .011, and its interaction with Session was Δ = −1.699 ms/block, 95% CI [−5.997, 2.600], F(1, 17791.01) = 0.60, p = .439. The three-way term provided evidence of predictability-related changes in cueing slopes, averaged over sessions. The four-way term did not establish that this modulation differed between sessions.

**Figure 9.**
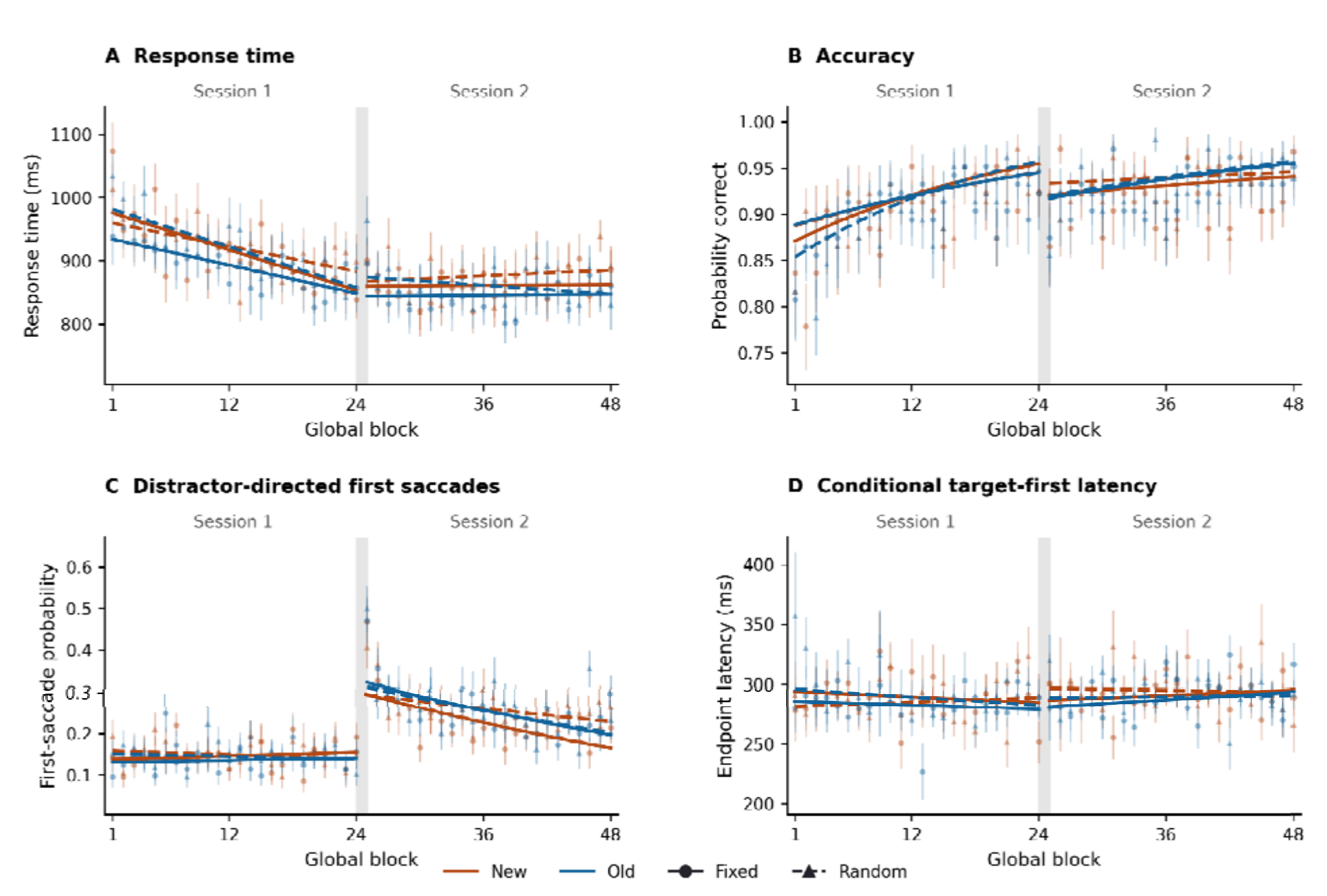
Blockwise performance and fitted learning trends in Experiment 2. Panels A–D show RT, accuracy, designated-L-directed first-saccade probability, and conditional target-first endpoint latency, respectively. Points are equally weighted means of participant-level means within each Block × Display × Predictability cell; error bars represent ±1 SEM across contributing participants. Lines show continuous-block mixed-model predictions, with separate slopes for each session; no model confidence bands are plotted. Blue denotes Old and orange New; circles and solid lines denote Fixed, and triangles and dashed lines denote Random. Blocks 1–24 comprise Session 1 (all items white); blocks 25–48 comprise Session 2 (designated L red). The gray band marks the session boundary. Empty participant cells are omitted without imputation.

**Figure 10.**
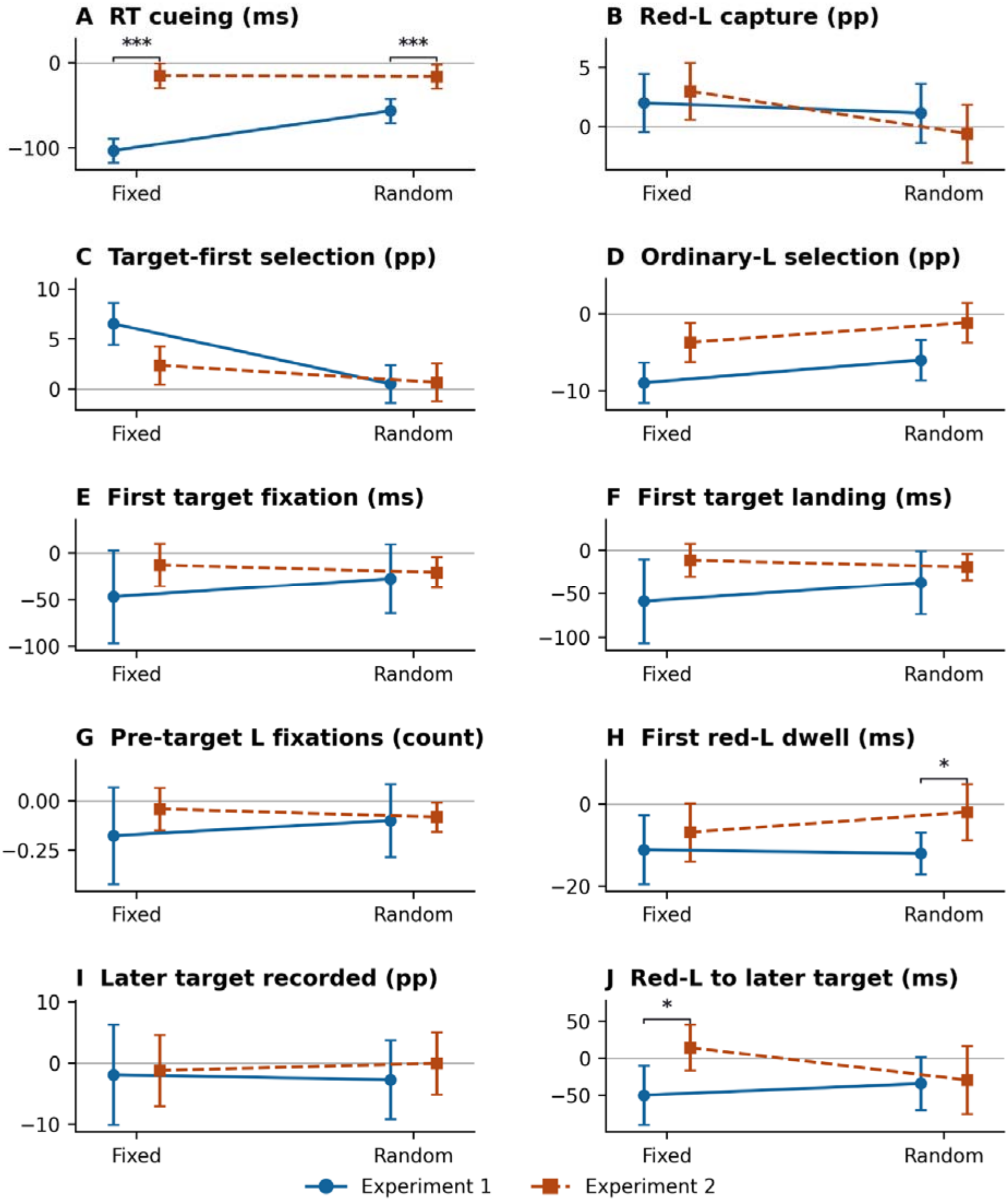
Direct comparison of contextual effects in Session 2 between Experiments 1 and 2. Points show Old−New contrasts separately for Fixed and Random conditions. Panels A–D show RT cueing, red-L first-saccade capture, target-first selection, and ordinary-L-first selection, respectively; panels E–J show first target fixation latency, first target landing latency, the number of preceding L fixations, first red-L fixation duration, probability of a subsequent target fixation, and the onset-to-onset interval from the first red-L fixation to a later target fixation when observed, respectively. Panels A–D show model-estimated contrasts; panels E–J show mean paired participant contrasts. Negative timing contrasts indicate faster performance on Old displays; negative count contrasts indicate fewer fixations; positive probability contrasts indicate increased selection or event occurrence (pp = percentage points). Blue circles and solid lines denote Experiment 1; orange squares and dashed lines denote Experiment 2. Error bars show nominal 95% confidence intervals, and the horizontal line marks zero. Brackets indicate direct between-experiment comparisons of the contextual effect within Fixed or Random conditions; one, two, and three asterisks denote p < .05, p < .01, and p < .001, respectively.

In the continuous-block model, accuracy increased across blocks, with a Block term of Δ = 0.032 log-odds units/block, 95% CI [0.025, 0.040], χ²(1) = 70.97, p < .001. The target-first-latency Block term was Δ = −0.011 ms/block, 95% CI [−0.306, 0.283], F(1, 5489.29) = 0.01, p = .939. This conditional latency did not show a clear overall linear trend under the specified model.

The fitted distractor-directed first-saccade probability declined across Session 2, whereas the fitted Session-1 trends were comparatively flat. The Block term was Δ = −0.013 log-odds units/block, 95% CI [−0.018, −0.008], χ²(1) = 23.32, p < .001, and Session × Block was Δ = 0.025 log-odds units/block, 95% CI [0.014, 0.035], χ²(1) = 21.83, p < .001. However, Block × Display × Predictability was Δ = 0.005 log-odds units/block, 95% CI [−0.016, 0.026], χ²(1) = 0.22, p = .638, and the four-way interaction with Session was Δ = −0.019 log-odds units/block, 95% CI [−0.061, 0.023], χ²(1) = 0.80, p = .370. The decline in capture therefore did not establish predictability-specific changes in contextual modulation.

In Session 2, the direct Fixed-minus-Random slope difference was −1.949 ms/block, 95% CI [−4.964, 1.066], z = −1.27, p = .205 for RT and 0.015 log-odds units/block, 95% CI [−0.012, 0.041], z = 1.08, p = .282 for distractor-directed first saccades.

### Recognition sensitivity

Pooled old/new discrimination did not differ significantly from chance (mean *d*′ = −0.139, 95% CI [−0.279, 0.001], *t*(25) = −2.04, *p* = .052). We then compared discrimination for Fixed and Random probes. Mean *d*′ was −0.027 for Fixed and −0.291 for Random. The paired difference was not significant (Δ = 0.264, 95% CI [−0.134, 0.663], *t*(25) = 1.37, *p* = .184).

### Direct cross-experiment comparisons

In Session 2 (**Figure 10**), RT contextual cueing (New−Old) was larger in Experiment 1 than Experiment 2, averaged across predictability (Δ = 64.10 ms, 95% CI [49.83, 78.37], p < .001) and separately for Fixed (Δ = 87.81 ms, p < .001) and Random trials (Δ = 40.39 ms, p < .001). The Fixed-minus-Random modulation was also larger in Experiment 1 (Δ = 47.42 ms, 95% CI [18.88, 75.96], z = 3.26, p = .001). For designated red-L capture, neither overall selection (Δ = 1.99 pp, p = .214), average contextual modulation (Δ = 0.37 pp, p = .766), nor Fixed-minus-Random modulation (Δ = −2.71 pp, p = .278) differed reliably between experiments.

The separate Session-2-only analysis yielded nominal between-experiment differences in target-first contextual modulation (Δ = 4.34 pp, 95% CI [0.45, 8.22], p = .029), the Random-condition dwell contrast (Δ = 10.09 ms, 95% CI [1.77, 18.41], p = .019), and average first-target-landing facilitation (Δ = 32.58 ms, 95% CI [3.46, 61.69], p = .029). Ordinary-L contextual modulation did not differ reliably (Δ = −0.39 pp, p = .882). These nominal eye-movement differences should not be interpreted as corrected evidence for distinct mechanisms.

## Discussion

The present study used a newly introduced color singleton as a diagnostic probe of how learned spatial contexts shape attentional selection. Rather than asking only whether familiar configurations facilitate search, we asked whether the attentional priority of an individual distractor depends on its consistency within a learned arrangement, and whether contextual facilitation reflects avoiding distraction or more efficient search following distractor selection. Three findings are central. First, contextual cueing occurred with both stable and variable target locations, but direct comparisons showed a substantially larger RT benefit and a larger modulation by singleton-location consistency in Experiment 1. Second, contextual facilitation was accompanied by increased target selection and more efficient target acquisition, with the clearest converging evidence in Experiment 1. Third, familiarity did not uniformly reduce distractor priority: ordinary-distractor selection decreased, whereas selection of the spatially consistent singleton could increase. In Experiment 1, familiarity additionally shortened singleton dwell and the interval to a subsequent target fixation. Together, these findings distinguish the contextual control of initial priority from search efficiency following distractor selection, extending the conventional account of contextual cueing beyond target localization alone.

### Contextual guidance and background rejection

The larger contextual cueing effect in Experiment 1 is consistent with an additional contribution of target-location guidance when the repeated configuration predicts a stable target location. This interpretation is supported by the eye-movement results: before the singleton was introduced, Old displays increased target-first selection in Experiment 1, whereas neither target-first nor ordinary-L-first selection differed significantly in Experiment 2. In Session 2, target-first selection increased in Fixed displays in both experiments, with a stronger Fixed-than-Random contextual modulation in Experiment 1. Familiar configurations also facilitated target landing and fixation in both experiments, and reduced the number of preceding L fixations in Experiment 1. These findings extend evidence that repeated distractor configurations can facilitate search even without a unique context–target association (Vadillo et al., 2021; Chen et al., 2024; Chen, Allenmark, et al., 2025; Chen, Merkuš, et al., 2025): stable target associations appear to offer an additional opportunity for efficient guidance. Nevertheless, the eye-movement contrasts between experiments were less robust than the RT contrasts, and the absence of a significant effect in one experiment does not establish an experiment difference.

The ordinary-distractor results refine the interpretation of background rejection. In Experiment 1, Old displays reduced initial ordinary-L selection in both Fixed and Random conditions; in Experiment 2, the reduction was significant in Fixed but not Random displays. This pattern does not support preferential rejection of Random distractors under variable target locations. Instead, it indicates that contextual learning can reduce selection of background items even when target guidance is available. Because first-saccade destinations compete for selection and repeated layouts can constrain target eligibility, reduced ordinary-L selection cannot uniquely identify active suppression independently of target facilitation. Guidance and background rejection should therefore be considered potentially complementary influences rather than mutually exclusive settings.

### The singleton as a probe of contextual priority

A distinctive contribution of the present paradigm is that the salient distractor was introduced only after observers had encountered the spatial arrangements without a color singleton. The manipulation made a previously encountered component salient without changing the target-defining feature. It thus probed whether contextual learning assigns uniform priority to irrelevant elements or weights them according to their relationship to the learned configuration. In Experiment 2, Old displays increased Fixed-singleton capture (2.99 percentage points), whereas Random-singleton capture did not differ significantly; the direct Fixed-minus-Random contextual modulation was significant (3.58 percentage points). Spatially conditioned analyses further showed increased Fixed capture at inner and outer locations in Experiment 2, with a larger relative modulation at inner locations. Experiment 1 showed opposite contextual effects for Fixed singletons at inner and outer locations: capture decreased at inner locations and increased at outer locations, although the whole-session predictability modulation was not significant. Crucially, the direct comparison of contextual capture modulation between experiments was not significant. The findings therefore identify selective contextual weighting of a salient distractor under specific conditions, rather than demonstrating that the two context–target regimes produce distinct capture mechanisms.

This pattern is informative because a uniform background-suppression account would predict reduced priority for irrelevant contextual elements. Instead, a familiar display can support faster search, reduced ordinary-L selection, and increased Fixed-singleton selection. The ordinary-L and singleton measures use different AOI assignment rules and are not directly complementary probabilities, so the data cannot establish an exact redistribution of selection probability. Nonetheless, their contrasting patterns challenge the assumption that efficient contextual search requires generalized distractor avoidance. A consistently located item may retain priority because it is informative about the repeated arrangement, whereas other distractors contribute less to search. This contextual-cue account is compatible with the observed effects, but cue usefulness was not independently manipulated. Explicit recognition did not significantly exceed chance in either experiment, and Fixed and Random recognition sensitivity did not differ significantly. Thus, the account does not require conscious recognition, but neither implicit cue retrieval nor the singleton’s functional value has been demonstrated. The possibility also differs from contextual misguidance to a formerly relevant target location (Zinchenko et al., 2020), because the salient item here was introduced at a designated distractor location.

This interpretation complements research on experience-dependent attentional settings (Awh et al., 2012; Folk et al., 1992; Leber & Egeth, 2006). Whereas previous studies manipulated the target-selection strategy or associated it with incidental scene contexts (Cosman & Vecera, 2013; but see Cochrane & Pratt, 2021), the present approach probes the consequences of learning spatial configurations that are themselves useful for search. It also differs from studies in which observers directly learn to suppress frequently occupied salient-distractor locations (Sauter et al., 2018; Wang et al., 2019; Gao et al., 2023). Contextual learning has been shown to reduce abrupt-onset interference (Peterson & Kramer, 2001a, 2001b), and reductions in singleton capture can generalize to novel displays (Jungerius, Perizonius, & Slagter, 2024). The present findings qualify a uniform avoidance interpretation: spatial consistency can be associated with increased, rather than reduced, overt singleton selection. Whether this reflects contextual cue value, global spatial history, or another source of priority remains open.

### The singleton as a probe of search efficiency following distractor selection

The second distinctive contribution of the singleton manipulation is to separate the initial selection of a salient distractor from the subsequent course of search. In Experiment 1, familiar displays shortened the first red-L fixation by 11.56 ms and the interval from that fixation to a subsequent target fixation by 43.05 ms, averaged across Fixed and Random conditions. These significant effects accompanied earlier overall target acquisition and fewer preceding L fixations. Thus, contextual guidance may benefit search not only by increasing the probability of selecting the target initially, but also by facilitating attentional reallocation after an irrelevant item has been selected. This offers a candidate explanation for the coexistence of contextual cueing and increased initial singleton selection in particular spatial conditions. The contextual effects on dwell and subsequent target-fixation latency did not significantly depend on singleton-location consistency, and Experiment 2 did not show significant contextual effects on these measures of search following distractor selection. The data therefore suggest a broader contextual benefit in subsequent search rather than a demonstrated Fixed-specific recovery mechanism.

Importantly, the first recorded red-L fixation was not necessarily the first fixation of the trial, and the subsequent-target interval was defined only when a later target fixation occurred. The analyses therefore characterize search following singleton fixation, rather than isolating recovery from initial capture or showing that faster recovery mediates the RT advantage. Nevertheless, they reveal a dimension of contextual control that neither overall RT nor first-saccade capture alone can resolve: similar initial susceptibility to distraction may be accompanied by different efficiencies of subsequent search.

### Learning over time

Both experiments showed practice-related improvements in search speed and accuracy and earlier target acquisition across sessions. Selection of the designated L increased when it became red, but singleton capture subsequently declined across Session 2. Neither experiment showed significant predictability-dependent changes in the contextual capture slope. RT cueing increased across blocks in Experiment 1 (1.37 ms/block, p = .007), without a significant predictability-dependent slope difference. Experiment 2 showed a decrease in Fixed-minus-Random cueing across blocks (−2.80 ms/block, p = .011), but no significant overall cueing slope or Session-2-specific modulation. These findings indicate practice-related changes in search efficiency and adaptation to distraction, without identifying a setting-specific learning trajectory. Because the original context–target contingencies continued after singleton introduction, the effects cannot be attributed exclusively to retrieval of a previously learned setting rather than ongoing contextual and singleton learning.

## Conclusion

The central contribution of the present study is to show how a salient distractor introduced into a learned configuration can reveal aspects of contextual control that are obscured by overall search performance. Contextual learning can facilitate target acquisition while preserving or increasing the priority of a spatially consistent distractor, and can benefit search following singleton fixation. The evidence favors a multidimensional account in which learned spatial context influences both initial selection and search efficiency following distractor selection. It does not establish preferential suppression of Random singletons or distinct guidance and suppression settings, but it identifies contextual priority weighting and search efficiency following distractor selection as complementary aspects of how familiar configurations support visual search.

## Acknowledgments

This work was supported by German Research Foundation (DFG) grants CH3093/1-1 and SH 166/10-1, awarded to SC and ZS, respectively.

